# SAF-A/HNRNPU and Ki-67 exchange chromatin-bound RNAs during mitosis to promote normal chromosome individualization

**DOI:** 10.64898/2026.12.17.774892

**Authors:** Kaitlyn Alimenti, Judith A. Sharp, Michael D Blower

## Abstract

Mitotic entry requires extensive chromatin remodeling, including the removal of RNA from chromatin and the assembly of the perichromosomal layer (PCL). Whether these two pathways are mechanistically coupled is not known. Here we show that mitotic redistribution of SAF-A:RNA complexes is temporally and functionally linked to PCL organization. Fixed- and live-cell imaging in RPE-1 and DLD-1 cells reveals that during prophase chromosomal association of SAF-A and the PCL scaffold Ki-67 is mutually exclusive, with reciprocal exchange occurring immediately before nuclear envelope breakdown. During anaphase SAF-A and Ki67 briefly co-occupy chromatin. Acute degron-mediated depletion of SAF-A increased Ki-67 loading onto prometaphase and anaphase/telophase chromosomes, whereas ectopic retention of SAF-A:RNA complexes delayed Ki67 PCL localization. Conversely, depletion of Ki-67 delayed SAF-A eviction from prometaphase chromosomes but did not alter SAF-A reloading in late mitosis, indicating that Ki-67 actively promotes SAF-A:RNA release at mitotic onset without affecting its chromatin binding in anaphase. Unexpectedly, retaining SAF-A:RNA complexes on chromosomes rescued the chromosome individualization defects caused by Ki-67 loss, restoring normal chromosome individualization. These findings indicate that chromatin-tethered transcripts can substitute for Ki-67 as a biological surfactant and show that a temporally correlated exchange of chromatin:RNA interactions is important for mitotic chromosome individualization and segregation.

## Introduction

Cell division requires extensive restructuring of chromatin to ensure its faithful segregation into daughter cells. At the onset of mitosis, multiple distinct pathways act simultaneously to erase interphase chromatin structure and establish condensed, individualized chromosomes. Most work on mitotic chromatin structure has focused on understanding the action of enzymes that work directly on chromatin, such as condensin I and II and topoisomerases. In contrast, much less is known about how chromatin:RNA interactions influence mitotic chromatin structure.

During mitosis transcription is silenced, chromatin:RNA interactions are dispersed, and the remnants of the nucleolus are redistributed to the chromosome periphery. However, it is not clear how these changes in RNA metabolism are related.

Tethering of fully processed transcripts to chromatin is mediated by scaffold attachment factor A (SAF-A), also known as heterogeneous nuclear ribonucleoprotein U (hnRNPU). SAF-A is a highly abundant and dynamic nuclear protein with a rapid Fluorescence Recovery After Photobleaching (FRAP) half-time of ∼2.5 seconds (Sharp *et al*., 2025, 2026). During interphase, SAF-A colocalizes with RNAPII (Marenda *et al*., 2024), with its C-terminal RGG repeat domain binding RNA and its N-terminal SAP domain binding chromatin. SAF-A is essential for cell viability, as its loss is lethal in human tissue culture cells and embryonically lethal in mice (Roshon and Ruley, 2005; Ye *et al*., 2015; Tsherniak *et al*., 2017). Acute depletion of SAF-A results in mRNA splicing defects and mislocalization of long noncoding RNA (lncRNA) (Hasegawa *et al*., 2010; Ye *et al*., 2015; Nozawa *et al*., 2017; Sharp *et al*., 2020, 2025, 2026). At the onset of mitosis, the DNA binding domain of SAF-A is phosphorylated by Aurora B kinase, triggering removal of SAF-A:RNA complexes from late G2/prophase chromosomes (Sharp *et al*., 2020). SAF-A reassociates with chromosomes during late anaphase and telophase, although the mechanisms regulating its reloading remain poorly understood (Ren *et al*., 2025). Inhibiting Aurora B kinase phosphorylation of SAF-A prevents removal of transcripts from mitotic chromosomes and causes defects in metaphase chromosome alignment and anaphase segregation (Sharp *et al*., 2020). Therefore, relocalization of SAF-A:RNA complexes during cell division contributes to the fidelity of chromosome segregation.

Formation and disassembly of the perichromosomal layer (PCL) regulates mitotic chromosome individualization. Ki-67 is an essential component of the PCL and is under tight cell cycle regulation (Booth *et al*., 2014). During G1, S, and G2, Ki-67 localizes to the nucleolar cortex and rim (Sobecki *et al*., 2017). Upon mitotic entry, CDK1-dependent hyperphosphorylation of Ki-67 promotes its relocalization to the surface of mitotic chromosomes during late prophase (Endl and Gerdes, 2000; Saiwaki *et al*., 2005), where it functions as a key scaffold for PCL assembly (Booth *et al*., 2014, 2016; Takagi *et al*., 2018). Hyperphosphorylated Ki-67 has been proposed to adopt an extended conformation and act as a biological surfactant, preventing intermingling of neighboring chromosomes (Cuylen et al, 2016; Takagi et al, 2016). During late mitosis, dephosphorylation of Ki-67 by protein phosphatase 1 (PP1) triggers PCL disassembly, followed by Ki-67 degradation through the ubiquitin-proteasome system (Booth *et al*., 2014; Sobecki *et al*., 2017). Prior to its disassociation from mitotic chromosomes Ki-67 may adopt a collapsed confirmation to promote chromosome aggregation and exclusion of large cytoplasmic particles from the nuclear space (Cuylen-Haering *et al*., 2020; Hernandez-Armendariz *et al*., 2024). The mitotic relocalization Ki-67 and SAF-A are temporally anticorrelated, suggesting these two pathways may be functionally linked. Understanding the interplay between SAF-A and Ki-67 mitotic localization will provide mechanistic insight into the pathways mediating chromosome individualization during prophase and chromosome decondensation in telophase.

Here, we show that removal of SAF-A:RNA complexes from mitotic chromosomes is coupled to PCL organization. Retention of SAF-A:RNA complexes on mitotic chromosomes delays recruitment of Ki-67 to chromosomes whereas acute SAF-A depletion accelerates Ki-67 loading and PCL formation. Conversely, acute Ki-67 depletion delays eviction of SAF-A:RNA complexes from chromosomes at mitotic. Surprisingly, chromosome individualization defects following Ki-67 depletion were partially rescued by ectopic retention of SAF-A:RNA complexes on mitotic chromosomes, suggesting that tethered transcripts can act as a biological surfactant. These findings reveal an unexpected complexity in the regulation of chromatin:RNA interactions during mitosis.

## Results

### Ki-67 association with mitotic chromosomes depends on SAF-A eviction

To understand how SAF-A and Ki-67 redistribution pathways are related, we examined SAF-A and Ki-67 mitotic localization in near-diploid, karyotypically stable RPE-1 cells. In early prophase we observed loss of SAF-A from chromosomes at the same time as Ki-67 began to bind to chromatin. Importantly, we never observed SAF-A and Ki-67 occupying the same chromatin region (Figure 1A-C). Prior to nuclear envelope breakdown, most SAF-A was removed from chromosomes, and Ki-67 formed a near-continuous layer surrounding the chromosomal surface (Figure 1A). During late anaphase and telophase, a subpopulation of cytoplasmic SAF-A began to load onto chromosomes, coinciding with removal of Ki-67 from chromosomes and redistribution to the cytoplasm or pre-nucleolar bodies. As at mitotic onset, newly reloaded SAF-A never colocalized with Ki-67 on chromosomes (Figure 1A,D). These results suggest that SAF-A and Ki-67 chromatin binding is mutually exclusive during mitosis.

**Figure 1:**
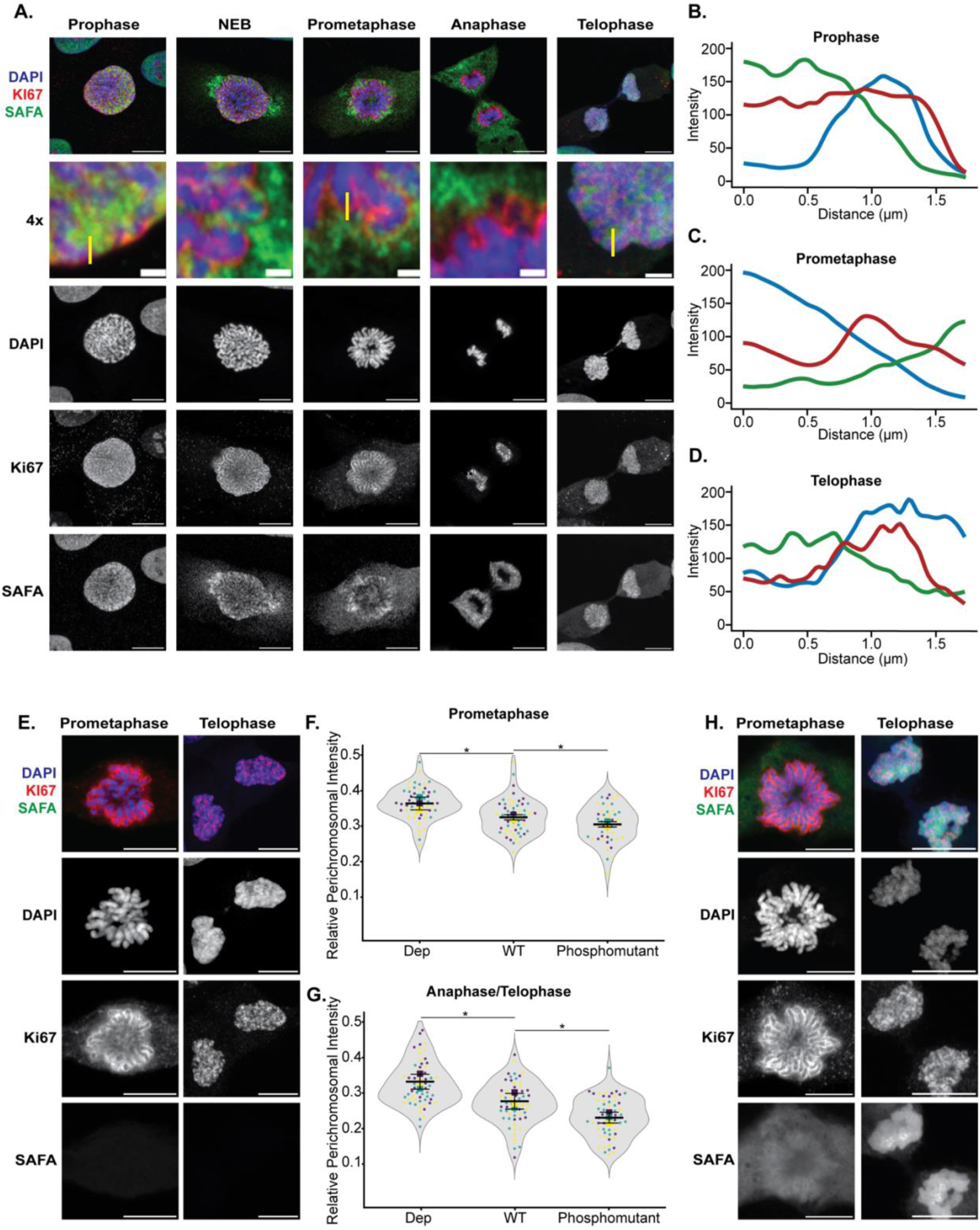
A: Immunofluorescence for Ki-67 and SAF-A across stages of mitosis B: Quantification of line drawn in prophase cell of DAPI, Ki-67, and SAF-A fluorescence intensities C: Quantification of line drawn in prometaphase cell of DAPI, Ki-67, and SAF-A fluorescence intensities D: Quantification of line drawn in telophase cell of DAPI, Ki-67, and SAF-A fluorescence intensities E: Immunofluorescence for Ki-67 in SAF-A depletion condition in prometaphase and telophase cells F: Quantification of Ki-67 chromosomal edge:total cell intensity in prometaphase in SAF-A wt, SAF-A depleted, or SAF-A AA conditions G: Quantification of Ki-67 chromosomal edge:total cell intensity in anaphase/telophase in SAF-A wt, SAF-A depleted, or SAF-A AA conditions H: Immunofluorescence for Ki-67 in SAF-A AA condition in prometaphase and telophase cells

To determine if SAF-A removal is mechanistically linked to Ki-67 relocalization, we used an auxin-inducible degron system previously established in RPE-1 cells(Sharp *et al*., 2020, 2025, 2026). Simultaneous treatment with 1 µM doxycycline (dox) and 1 µM indole-3-acetic acid (IAA) for 24 hours led to near-complete depletion of endogenous SAF-A-mAID-mCherry (Sharp *et al*., 2020, 2025, 2026; Alimenti *et al*., 2026). Immunofluorescence for Ki-67 was performed in cells acutely depleted of SAF-A for 24 hours. Quantitative image analysis was conducted using an in-house ImageJ/Fiji pipeline to measure Ki-67 fluorescence intensity on the chromosome periphery in SAF-A depleted cells in prometaphase, metaphase, and anaphase/telophase. SAF-A depletion resulted in a statistically significant increase of Ki-67 localized to prometaphase and anaphase/telophase chromosomes (Figure 1E-G). This result suggests that SAF-A eviction affects the timing and quantity of Ki-67 redistributed to the periphery of mitotic chromosomes.

If the timing of Ki-67 redistribution is dependent on SAF-A removal, then retention of SAF-A:RNA complexes would perturb Ki-67 recruitment to mitotic chromosomes. To test this hypothesis, we used a SAF-A degron cell line engineered with a dox inducible SAF-A with Ser14 and Ser26 mutated to alanine residues (SAF-A-AA) which cannot be phosphorylated by Aurora B kinase and leads to ectopic retention of SAF-A:RNA complexes on mitotic chromosomes (Sharp *et al*., 2020). We depleted endogenous SAF-A and expressed SAF-A-AA-GFP for 24 hours followed by immunofluorescence for Ki-67. Retention of SAF-A:RNA complexes on mitotic chromosomes significantly decreased the amount of Ki-67 localized to the periphery of prometaphase and anaphase/telophase chromosomes (Figure 1F-H). This result suggests retention of SAF-A on mitotic chromosomes perturbs the timing of PCL assembly by potentially sterically hindering Ki-67 loading.

### Ki67 loading onto chromatin coincides with SAF-A eviction

To track SAF-A and Ki-67 localization throughout mitosis we generated a live-cell imaging cell line in the background of a previously published SAF-A degron line in near-diploid, DLD-1 cells (Sharp *et al*., 2020). Endogenous SAF-A was tagged with an AID and mCherry fluorophore (SAF-A-AID-mCherry). A SNAP tag was knocked into the 3’ end of one of the Ki-67 alleles using CRISPR-Cas9 editing, and an H2B-GFP construct was stably expressed via lentiviral transduction (Figure 2A,B). Cells were synchronized in G2 by 16 hour RO-3306 treatment, labeled with a SNAP tag dye, and released into mitosis by washing out RO-3306 from the cell culture media. Cells were imaged every 2 minutes to track their progression through mitosis (Figure 2C). Nuclear envelope breakdown (NEB) was defined by cytoplasmic accumulation of SAF-A and set as T=0. Chromosomal intensity of Ki67 and SAF-A was measured from 10 minutes before NEB (T=-10) to 10 minutes after (T=10). The change in chromosomal intensity over the 20 minute time interval was plotted for Ki-67 and SAF-A (Figure 2B). Approximately five minutes before NEB, Ki-67 chromosomal intensity increased sharply, coinciding with decreasing SAF-A chromosomal intensity (Figure 2B). Following NEB, Ki-67 chromosomal intensity continued to increase, plateauing ∼5 minutes after NEB (Figure 2D). Simarily, SAF-A chromosomal association continued to decrease until ∼5 min after NEB (Figure 2B). To further quantify this interchange, we compared the change in chromosomal intensity for each protein before and after NEB. Ki-67 chromosomal intensity increased and SAF-A chromosomal intensity decreases following NEB (Figure 2E,F). These live-cell imaging data corroborate our fixed-cell results and further resolve the temporal relationship between SAF-A and Ki-67 redistribution.

**Figure 2:**
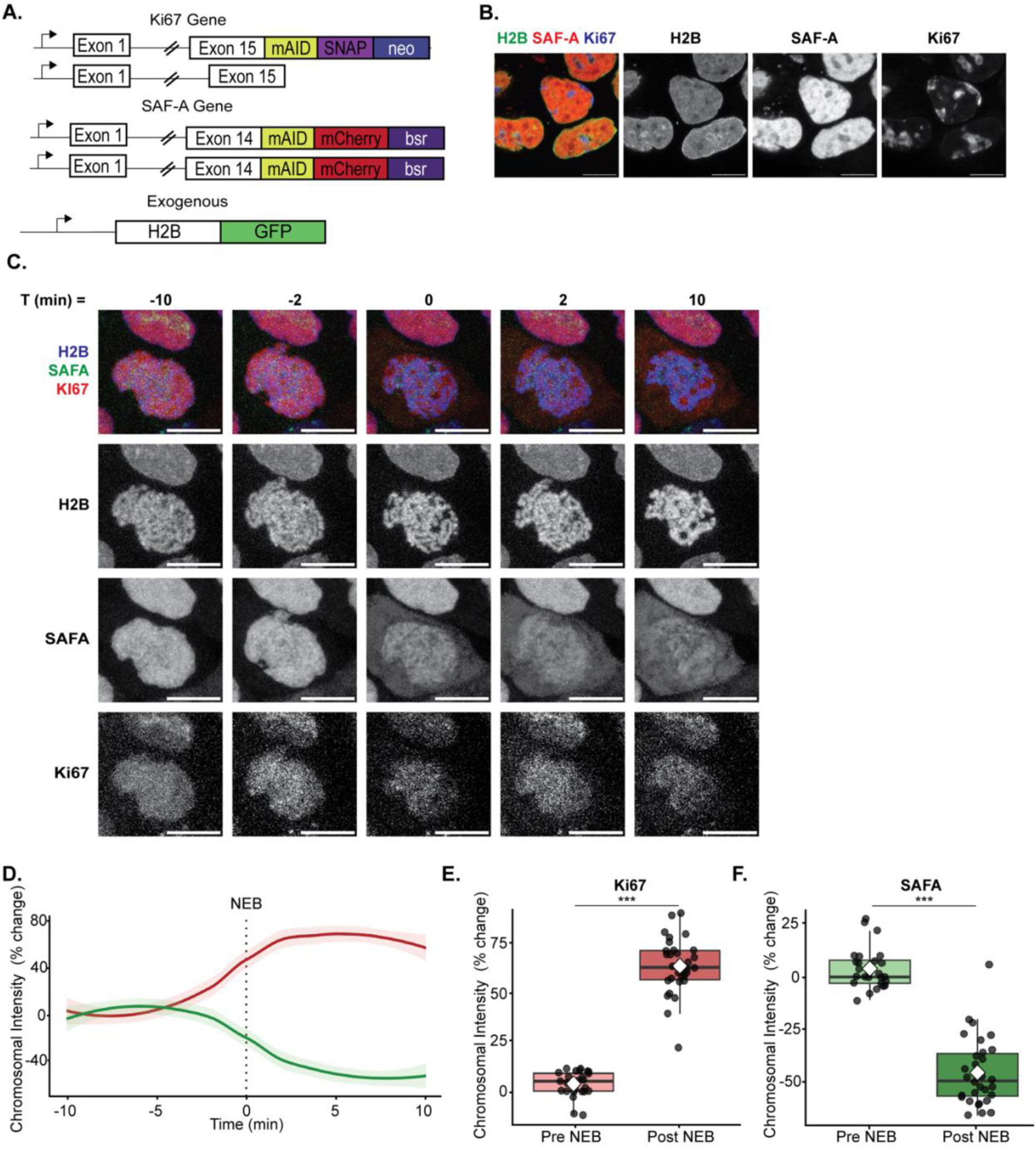
A: Schematic of SAF-A and Ki-67 endogenously tagged with mCherry and Snap, respectively, in DLD cells engineered with a dox inducible H2B-GFP construct B: Representative image of cell line outlined in panel A arrested in RO-3306 for 16 hours C: Live cell imaging of SAF-A eviction from chromosomes in late G2 (n= 5 cells) with SNAP labeled Ki67 and stably integrated H2B-GFP. T= 0 is NEB D: Quantification of SAF-A and Ki67 levels on chromosomes from imaging schematic of panel C. Data presented as percent change from T=0. E: Analysis of Ki67 quantification in panel D. Data points grouped into Pre v.s Post NEB F: Analysis of SAF-A quantification in panel D. Data points grouped into Pre v.s Post NEB

We show that SAF-A eviction and Ki-67 loading occur as a tightly coupled, near-reciprocal exchange on chromosomes beginning shortly before and continuing through NEB.

### SAF-A reloading onto chromosomes in late mitosis coincides with Ki-67 eviction

To track the concurrent removal of Ki-67 and reloading of SAF-A at the end of mitosis, we synchronized SAF-A-AID-mCherry Ki-67-SNAP H2B-GFP cells with a 16 hour RO-3306 treatment, labeled with a SNAP-tag dye, and washed to remove RO-3306 from the culture media. Images were acquired every 2 minutes to capture protein localization over mitosis and the ratio of chromosomal to total intensity for Ki67 and SAF-A were quantified (Figure 3A). SAF-A reloading occurred in late anaphase cells as indicated by colocalization with H2B-GFP. T=0 was defined as the imaging frame in which SAF-A association with H2B-GFP was first visible. To confirm that we had accurately identified SAF-A reloading, we measured the change in SAF-A chromosomal intensity over the twenty minute monitoring window. As expected, SAF-A chromosomal intensity was significantly higher following initiation of SAF-A reloading. Ki-67 chromosomal intensity in the 10 minutes following SAF-A reloading was modestly decreased compared to the ten minutes before SAF-A reloading. Dissociation of Ki-67 with late mitotic chromosomes was gradual, rather than an abrupt eviction over a single imaging frame.

**Figure 3:**
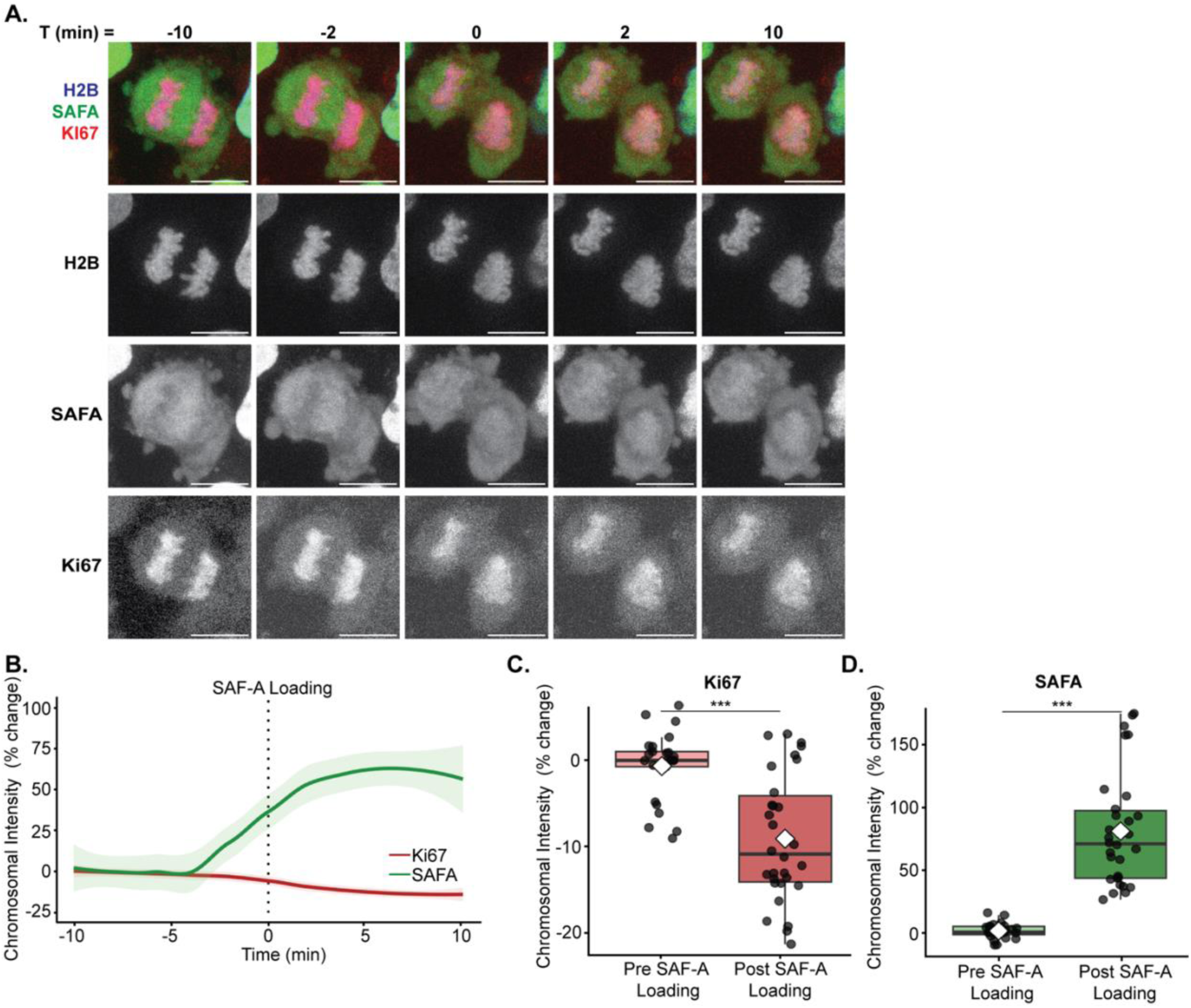
A: Live cell imaging of SAF-A reloading onto chromosomes in anaphase/telophase (n= 5 cells) with SNAP labeled Ki67 and stably integrated H2B-GFP. T= 0 is defined as initiation of SAF-A reloading. B: Quantification of SAF-A and Ki67 levels on chromosomes from imaging schematic of panel A. Data presented as percent change from T=0. C: Analysis of Ki67 quantification in panel B. Data points grouped into before vs after SAF-A reloading D: Analysis of SAF-A quantification in panel B. Data points grouped into before vs after SAF-A reloading

Together, these results indicate that in contrast to prophase SAF-A and Ki67 occupy chromosomes concurrently during late anaphase.

### SAF-A eviction from mitotic chromosomes is dependent on Ki67 loading

To determine whether the binding of Ki-67 to chromosomes speeds the release of SAF-A:RNA complexes during prophase, we generated a Ki-67 degron line in DLD-1 cells. Both Ki-67 alleles were modified at the 3′ end using CRISPR-Cas9 to introduce a minimal AID (mini-AID) degron and a SNAP tag into DLD-1 cells constitutively expressing AID2 (TIR1-F74G) (Supplemental Figure 1A) (Yesbolatova *et al*., 2020). Treatment with 1 µM 5-phenyl-indole-3-acetic acid (5-Ph-IAA) for 24 hours led to near-complete depletion of Ki-67 (Supplemental Figure 1B,C). Following 24-hour Ki-67 depletion, cells were fixed, and immunofluorescence for SNAP and SAF-A was performed. As previously reported, Ki-67 depletion resulted in abnormal mitotic chromosomal morphology (Booth *et al*., 2014; Cuylen *et al*., 2016; Takagi *et al*., 2018; Garwain *et al*., 2021).

Chromosomes lacked individualization and failed to adopt the hallmark rosette shape in prometaphase (Figure 4A). We quantified the amount of SAF-A associated with chromosomes across prometaphase, metaphase, anaphase, and telophase following Ki-67 depletion. Ki-67 depletion resulted in increased association of SAF-A with prometaphase chromosomes (Figure 4B). However, this increased SAF-A population was evicted by metaphase as no difference in SAF-A chromosomal intensity was detected at any subsequent mitotic stage. Notably, in anaphase, SAF-A intensity trended toward an increase in Ki-67-depleted cells, although this difference was not statistically significant (Figure 4B). Together, these results support a model in which Ki-67 promotes dissociation of SAF-A:RNA complexes from chromosomes, but eviction of Ki-67 does not drive SAF-A reloading onto late mitotic chromosomes.

**Figure 4:**
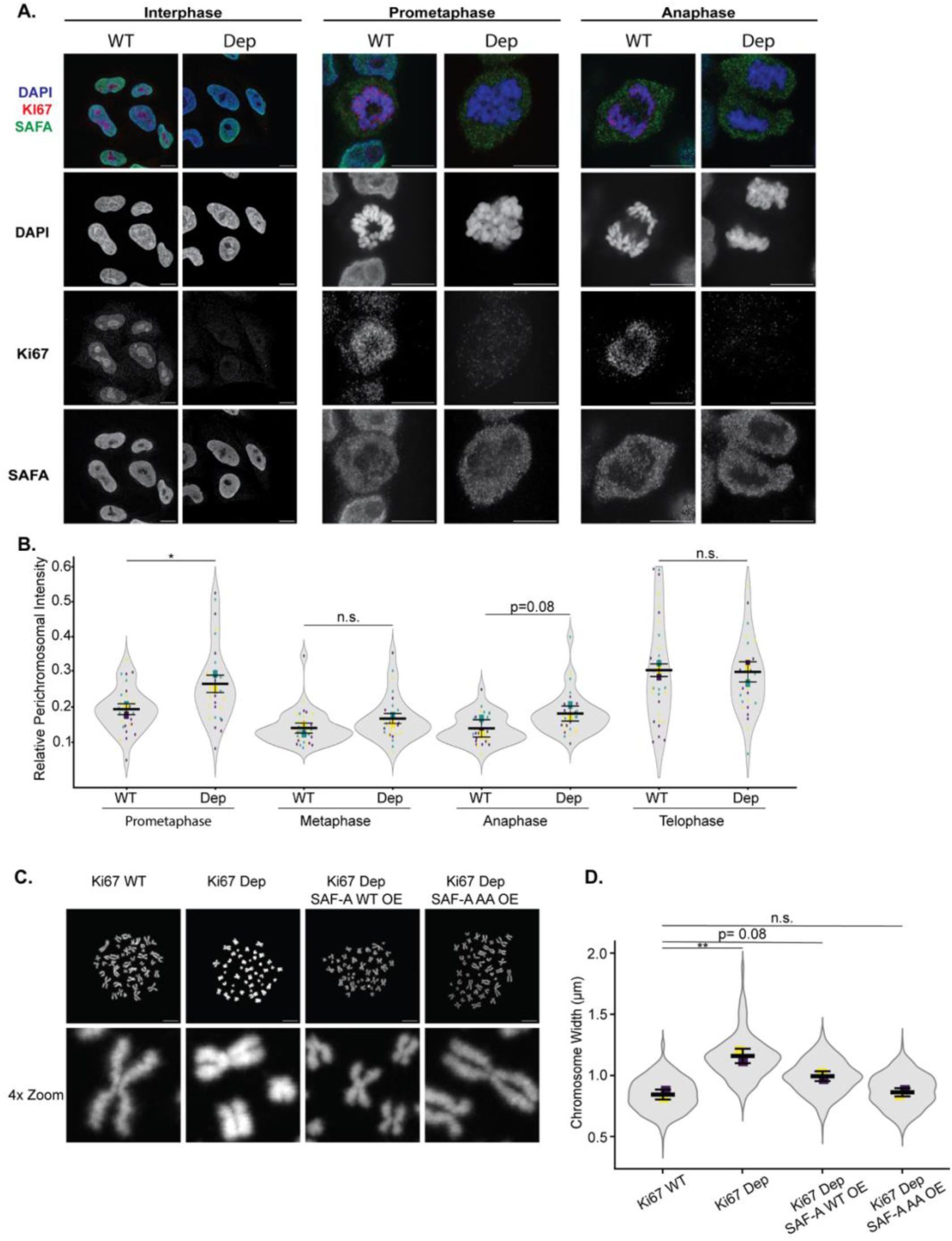
A: Localization of SAF-A in Ki-67 WT or Dep conditions in interphase, prometaphase, and anaphase B: Quantitation of the chromosomal to total cell intensity of SAF-A in Ki-67 WT or Dep across the stages of mitosis C: Metaphase spreads of cell with endogenous Ki-67 expression or depletion with overexpression of SAF-A WT or SAF-A AA constructs. D: Quantitation of chromosomal width in conditions displayed in panel C.

**Figure 5:**
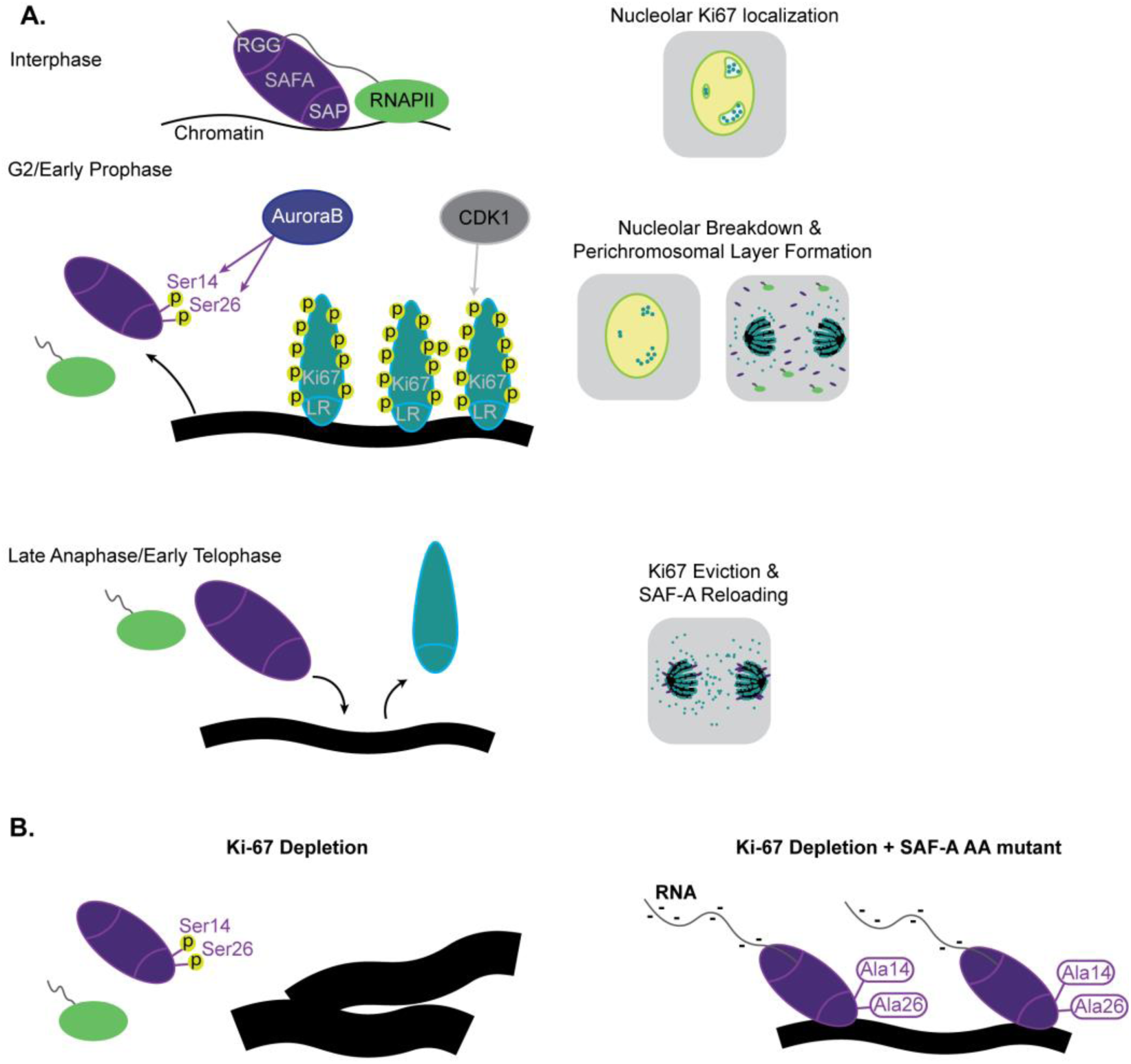
A: Model of Ki67 and SAF-A reciprocal mitotic redistribution B: Model of ectopic retention of SAF-A:RNA complexes acting as a biological surfactant to rescue chromosome individualization defects in Ki-67 depletion conditions.

### Chromatin-bound SAF-A:RNA complexes can substitute for Ki67 to promote chromosome individualization

It has been proposed that Ki-67 promotes chromosome individualization by acting as a biological surfactant (Cuylen *et al*., 2016). Upon mitotic entry, quantitative mass spectrometry has identified over 70 residues in the repetitive domain of Ki-67 that are phosphorylated, likely by CDK1 (Yamazaki *et al*., 2020). These phosphorylated residues form regions of high negative charge density that promote an extended conformation of Ki-67 (Ma *et al*., 2022; Yamazaki *et al*., 2022). It has been proposed that RNA binding to SAF-A promotes oligomerization, resulting in multimerized SAF-A:RNA complexes (Nozawa *et al*., 2017; Caudron-Herger *et al*., 2019). The high concentration of negatively charged RNA bound to oligomerized SAF-A complexes may mimic that of hyperphosphorylated Ki-67. Therefore, retention of SAF-A:RNA complexes on mitotic chromosomes may rescue chromosomal individualization defects present following Ki-67 depletion. To test this hypothesis, we overexpressed wildtype SAF-A or a phosphomutant SAF-A construct (SAF-A-AA) in our Ki-67-SNAP-mAID cell line (Supplemental Figure 1DE).

Following 24 hours of Ki-67 depletion, cells overexpressing SAF-A-AA, which remains bound to mitotic chromosomes, displayed prometaphase chromosomes with extended arms that formed a rosette shape with clearly individualized chromosome arms (Supplemental Figure D-F). To quantify the potential rescue of chromosome individualization by SAF-A AA overexpression, we generated mitotic spreads of cells depleted of Ki-67 alone or Ki-67 depletion with overexpression of SAF-A or SAF-A AA (Figure 4C). The chromosomal width was measured for each condition using ImageJ/Fiji. Compared to untreated cells, Ki-67 depleted cells displayed a significant increase in chromosome width (Figure 4D). Co-depletion of Ki-67 with overexpression of SAF-A-AA rescued chromosome width abnormalities (Figure 4D).

Overexpression of wild-type SAF-A partially rescued chromosome width abnormalities, suggesting that overexpressing SAF-A may drive its association with mitotic chromosomes (Figure 4D). Together, our results suggest that SAF-A:RNA complexes can promote chromosome individualization, likely by acting as a biological surfactant. This result is consistent with our observation that RNA tethered to chromosomes through the SAF-A RGG domain is sufficient to replace the function of Ki67 (Watanabe et al. 2026).

## Discussion

Faithful chromosome segregation during mitosis depends on the coordinated remodeling of interphase chromatin structure. Failure to form condensed, individualized chromosomes can impair chromosome segregation, leading to chromosome instability and aneuploidy (Santaguida and Amon, 2015; Hosea *et al*., 2024; Hervé *et al*., 2025). Two key pathways that remodel chromatin at mitotic onset include RNA removal from chromatin and PCL formation (Booth *et al*., 2014; Cuylen *et al*., 2016; Palozola *et al*., 2017; Sharp *et al*., 2020). Loss of RNA removal from chromatin or Ki-67-dependent PCL assembly produces chromosome segregation and individualization defects, respectively. However, whether these two pathways are mechanistically coupled has not been previously investigated.

Here, we demonstrate mitotic redistribution of SAF-A:RNA complexes is temporally and functionally coupled to PCL assembly. Using both fixed- and live-cell imaging, we show that SAF-A and Ki-67 chromosomal association is mutually exclusive throughout mitosis, with a reciprocal exchanges in early prophase and a slower exchange in anaphase/telophase. Ectopic retention of SAF-A:RNA complexes on chromosomes delayed Ki-67 loading at mitotic onset, while acute SAF-A depletion accelerated it. Ki-67 depletion delayed SAF-A disassociation from mitotic chromosomes without affecting SAF-A reloading in anaphase/telophase, suggesting that Ki-67 actively promotes SAF-A:RNA eviction during prophase but does not affect SAF-A reloading during PCL disassembly. Finally, ectopic retention of SAF-A:RNA complexes on mitotic chromosomes rescued chromosome individualization defects caused by Ki-67 depletion, suggesting that transcripts tethered to SAF-A can function as a biological surfactant. Together, these findings provides a mechanistic link between pathways that remove chromosomal RNAs during mitosis with those that individualize chromosomes.

Our results suggest that SAF-A:RNA complexes sterically hinder Ki-67 binding. The SAP domain of SAF-A and the LR domain of Ki-67 may compete for the same binding region on mitotic chromosomes. A nucleosome interactome database generated by nucleosome affinity proteomics identified the acidic patch as the primary binding site for both SAF-A and Ki-67 (Skrajna *et al*., 2020). However, this study was limited to interphase cells. Phosphorylation and subsequent dephosphorylation of SAF-A and Ki-67 during mitosis likely alter nucleosome affinity.

Recent work has demonstrated an additional distinct and parallel pathway to remove RNA from mitotic chromosomes. The cohesin release factor Wings Apart-Like Protein Homolog (WAPL) opens cohesin rings and strips cohesin from euchromatic regions (Tedeschi *et al*., 2013; Yuan *et al*.). In WAPL-depleted cells nascent transcripts are retained along the surface of mitotic chromatin, resulting in segregation defects similar to those observed under ectopic SAF-A:RNA mitotic retention conditions (Perea-Resa *et al*., 2020). Our results here suggest RNA retained on mitotic chromosomes can promote chromosome individualization in the absence of Ki-67. This result suggests SAF-A-mediated chromatin:RNA interactions and Ki-67 may have redundant functions as a biological surfactant on mitotic chromosomes. In the future it will be important to understand if PCL formation is dependent on the eviction of RNA through the WAPL mediated pathway.

## Materials and Methods

### Cell culture and drug treatment

hTERT immortalized RPE-1 cells (gift from Brian Chadwick, Florida State University; ATCC CRL-4000) were cultured in DMEM/F12 (Sigma) + 10% FBS (Cytiva) + Pen/Strep. For SAF-A depletion experiments, cells were treated with 1 µM doxycycline (dox, D344, MilliporeSigma) and 1 µM 3-indole acetic acid (IAA, I-5148, MilliporeSigma) for the 24 hours. To induce SAF-A allele exchange with SAF-A AA, cells were incubated with 1 µM dox and 1 µM IAA for 24 hours. For Ki-67 depletion, cells were treated with 1 µM doxycycline (dox, D344, MilliporeSigma) and 1 µM (5-phenyl-indole-3-acetic acid (5-Ph-IAA, IA1388, MilliporeSigma) for 24 hours. Cell synchronization was accomplished by treatment with 8 µM RO-3306 (Selleck) followed by 5 washes with complete medium for mitotic release. For live cell imaging of Ki-67-SNAP, SNAP labeling was completed by incubating cells in complete medium supplemented with 1 µM of SNAP-Cell® 647-SiR dye (NEB, S9102S) for 30 minutes followed by 5 washes with complete medium and an additional 1-hour incubation. Expression of the NLS-HaloTag reporter construct was induced by incubating cells in complete medium with 1 µM dox for 24 hours. Cells were then labeled with HaloTag Oregon Green Ligand (G2801, Promega) at 0.2 μM for 15 minutes, washed 5 times in complete medium, and incubated in complete medium supplemented with 1 µM dox and 1 µM SPY650-DNA (CY-SC501, Cytoskeleton) for 1 hour. For cell synchronization with SNAP and HALO tags, all labeling steps were completed with complete medium supplemented with 8 µM RO-3306.

### Plasmid construction

All plasmids constructed for this publication were created using Infusion cloning. The GFP-tagged SAF-A AA allele, the FLAG- tagged SAF-A AA and SAF-A WT alleles, NLS-HALO, and H2B-GFP plasmids cloned into the lentiviral expression vector pLVX-TetOne-blast (Takara Bio). For the Ki-67 degron cell line we designed 500 to 750 bp homology regions flanking the target stop codon of Ki-67 and fused these to the mAID-SNAP selection cassette using Infusion cloning. We used the used the UCSC genome browser (GRCh38 assembly) CRISPR Tracks tool to identify a PAM sequence near the Ki-67 stop codon and to design a corresponding guide RNA for cloning into the BbsI sites of pX330-U6-chimeric_BB-CBhhSpCas9 (42230; Addgene). The construction of lentiviral plasmids pMB1109 (SAF-AAA-GFP), pMB1005 (pLV-PGK-hnrnp U-3XFLAG), pMB 1063 (pLV-PGK-hnrnpU S14A S26A-3X FLAG), and pMB 1541 (NLS-HALO) have been previously described (Sharp *et al*., 2020; Alimenti *et al*., 2026). For the H2B-GFP lentiviral plasmid, the H2B sequence was cloned from a H2B-YFP vector ordered from Addgene (#26000). All plasmid sequences were confirmed by whole plasmid sequencing.

### Cell lines

Construction of the SAF-A-mCherry degron line in RPE-1 and DLD-1 cells, RPE-1 rescue line expressing SAF-A-AA-GFP, and NLS-HALO RPE-1 reporter line has been previously described (Sharp *et al*., 2020; Alimenti *et al*., 2026). Lentivirus with H2B-GFP was synthesized and used for transduction into SAF-A-mCherry degron RPE-1 cells. For drug selection, the transfected RPE-1 cells were selected in medium containing 10 µg/ml of Blasticidin S HCL. Individual clones were selected and validated by fluorescent detect of GFP. The Ki-67 degron line was built in DLD-1 cells previously engineered to express TIR1-F74G in DLD-1 at the AAVS1 locus (Watanabe *et al*., 2025). TIR1-F74G DLD-1 cells were transfected with pMB1438 (Ki-67 C-Terminal HR with mAID-SNAP, PGK promoter-Neomycin resistant gene) and pMB1323 (Cas9 targeting Ki-67 C-Terminus) were transfected into DLD-1 cells expressing TIR1-F74G. Cells were selected for neomycin-resistant colonies for 2 wk. Single cell clones were harvested and validated by genotyping, western blot, and immunofluorescence.

### Cell fixation and Immunofluorescence

Cells were fixed with 4% PFA in 1× PBS for 10 min at room temperature, then permeabilized in PBS + 0.5% Triton X-100 for 15 min at room temperature. Cells were incubated in blocking buffer (PBS + 1% ultrapure BSA + 2% v/v Tween) with primary antibody overnight at 4°C. After 3 × 5 min washes with PBS cells were incubated with secondary antibody in blocking buffer for 1 hour at 37°C. Cells were then washed 3 × 5 min with PBS-T and mounted with mounting media including DAPI.

The following primary antibodies were used in this study for immunofluorescence: mouse Ki67 (61098, BD Biosciences), mouse SAF-A (INSERT), rabbit SNAP (made in house). Secondary antibodies used in immunofluorescence assays were as follows: donkey anti-rabbit Alexa Fluor 647 (709-605-149, Jackson Immunoresearch), donkey anti-rabbit Alexa Fluor 488 (711-545-152, Jackson Immunoresearch, donkey anti-mouse Cy3 (715-165-150, Jackson Immunoresearch).

### Immunoblotting

Cells were trypsinized and harvested, washed with PBS, and suspended in lysis buffer containing 25 mM Tris-HCl (pH 7.4), 150 mM KCl, 0.5% (v/v) NP-40, 2 mM EDTA, 1X Halt Protease Inhibitor Cocktail (Fisher Scientific) and lysed by sonication. Protein concentration of extracts was measured by Bradford assay. Equal volume of protein concentration for sample conditions were mixed into 1x Laemmli sample buffer and heating for 5 min at 95°C. Proteins were separated with an 8% SDS–PAGE gel, handmade and transferred to Immobilon (Millipore) by Trans-Blot Turbo (BIORAD) with 2.5 A for 10 min. Membranes were washed with PBS + 2 vol/vol% Tween 20 and blocked with PBS + 2 vol/vol% Tween 20 supplemented with 5% skim milk for 1 hour at room temperature. Then, primary antibody was supplemented to the blocking solution, and membranes were incubated overnight at 4°C, shaking. Membranes were washed with PBS + 2 vol/vol% Tween 20 for 5 min three times and incubated with secondary antibody in PBS + 2 vol/vol% Tween 20 and blocked with PBS + 2 vol/vol% Tween 20 supplemented with 5% skim milk for 1 h at room temperature. Then, membranes were washed with PBS + 2 vol/vol% Tween 20 for 5 min three times and incubated with Immobilon ECL Ultra Western horse radish peroxidase (HRP) Substrate (Millipore) for 5 min, then scanned in a Chemidoc MP imager (Bio-Rad). For the primary antibodies, 1/2,000 of anti-SAFA from mouse (Santa Cruz, sc-32315) and 1/10,000 of anti–α-Tubulin from mouse (Sigma, 9026). For secondary antibody, HRP-conjugated antibodies were used.

### Mitotic chromosome spreads

DLD-1 cells were treated for 16 hours prior with 8 µM RO-3306, followed by 5 washes with complete medium. After the final wash, cells were incubated in complete medium supplemented with X nocodazole ( ) for 4 hours. Cells were collected by mitotic shake off and spun for 15 min at 500g. Cells were resuspended in fresh 3:1 methanol to acetic acid by vertexing and then incubated for 5 minutes at room temperature. Cells were spun at 500g for 5 min and resuspended in 3:1 methanol to acetic acid for a total of 5 times. After the final resuspension, cells were left to incubate at 4 °C overnight. Cells were spun at 500g for 5 min and resuspended in 3:1 methanol to acetic acid. Cell suspension was pipetted dropwise onto glass slides. Then, the slides were allowed to dry fully and then incubated in 1 XPBS supplemented with DAPI for 15 min at room temperature. Then, slides were allowed to fully dried, and coverslips were secured on top of slides with mounting media.

### Image acquisition and analysis

Images were acquired using a Nikon A1R confocal microscope with a 60 x 1.4NA Vc lens. For fixed analysis, images were captures using a scan zoom of 2x or 4x (140 or 70 nm/pixel) using a Galvano or Resonant scanner. The number of biological replicates and total number of analyzed cells are included in each figure legend. Images were acquired as Z stacks spaced 0.2 µm apart. For live cell analysis, images were captured using a scan zoom of 2x (140 nm/pixel) using a resonant scanner with Z stacks spaced 5 µm apart. Images were acquired every 2 minutes for experiments with SAF-A-AID-mCherry Ki-67-SNAP H2B-GFP cells and every 5 minutes for experiments with SAF-A-AID-mCherry NLS-HALO cells.

For measuring peripheral chromosomal intensity of Ki-67 and SAF-A, a FIJI/ImageJ script was generated in-house. Maximum projections of Z-stack images were generated for each color channel. The DAPI channel was subtracted for background intensity and the edges of chromomsomes were detected by applying a 3×3 Sobel filter using the FindEdges feature. To create a mask, the image was then thresholded using the Default setting and refined using the Erode function. Pixel intensity was standardized by dividing the image by 255 to set a pixel range between 0 and 1. This generated mask was then applied to the SAF-A or Ki-67 channels to calculate the peripheral chromosomal intensity. For data analysis and visualization all values were presented as a ratio of peripheral chromosomal intensity to total cell intensity of the respective channel.

For measuring chromosomal width, maximum projections of Z-stack images were generated. A line was drawn across chromosomal arms using the line tool in ImageJ. Values for each chromosome arm were recorded as individual datapoints.

For live cell image analysis of SAF-A and Ki-67 chromosomal intensity at mitotic onset and mitotic exit, maximum projections were generated for the respective time series. A mask of the H2B-GFP channel was generated by subtracting for background intensity, applying a Gaussian blur with a sigma radius of 2, and thresholding with the default values. This mask was then applied to the Ki-67 and SAF-A channels to measure the chromosomal intensity for the respective time frame. Change in chromosomal intensity relative to that of the first frame in the denoted time interval was calculated for each protein.

For live cell image analysis of SAF-A chromosomal reloaded respective to NLS-HALO nuclear association, z-stack images across the indicated time series were generated for all channels recorded. The SPY650-DNA channel was subtracted for background fluoresence, a gaussian blur with a sigma radius of 2 was applied, and a threshold with the default setting was set to generate a mask of DNA+ regions. This mask was applied to the channels of SAF-A and NLS-HALO for the corresponding timepoint to calculate the chromosomal intensity. Total cell intensity was calculated by generating a mask from the SAF-A channel. To do so, the SAF-A channel was subtracted for background, a gaussian blur with a sigma radius of 4 was applied, and a threshold with the Huang setting was set to generate a mask of the whole cell. This mask was used to measure the total cell intensity of the SAF-A and NLS-HALO for each timepoint recorded. The ratio of chromsomal:total cell intensity was clauclated for each channel across timepoints and plotted for visualization. The inflection point of SAF-A and NLS-HALO association with DNA was measured using the "inflection" package in R and the ede function.

### Statistics

All experiments were repeated for a minimum of two biological replicates. Data are shown as mean ± standard error of biological replicates. For multiple comparisons, a one-way ANOVA with a post-hoc Tukey test was conducted. For single comparisons, a two-tailed unpaired or paired t-test of mean intensities was performed, as indicated in figure legends

## Acknowledgements

We thank the members of the Blower lab for their suggestions and contributions to this paper. This work was supported by funding from the NIH/National Institute of General Medical Sciences to M.D.B. (5RO1-GM122893).

---

**Supplemental Figure: 1.**
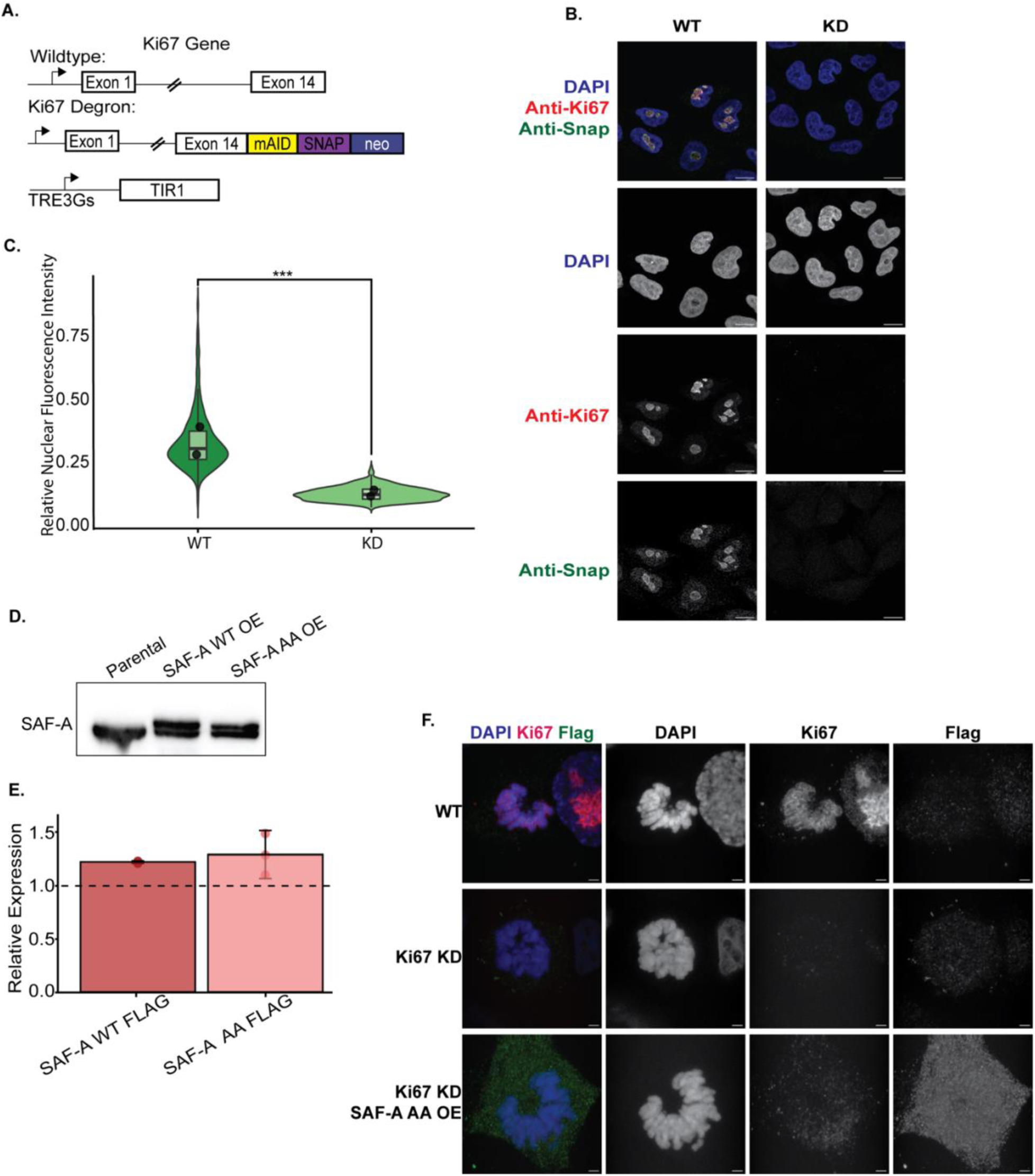
A: Schematic of Ki67 degron line with homozygous tagged aidSNAP B: Fluorescence intensity of ki67 immunofluorescence in far red snap labeled ki67aid cells with 24 hours of auxin treatment C: Quantification of ki67 immunofluorescence with 24 hours of auxin treatment D: Western Blot for SAF-A of wildtype cells, FLAG SAF-A WT overexpression, or FLAG SAF-A-AA overexpression E: Quantification of SAF-A protein levels in overexpressed cell lines from western blots represented in panel D. Data is presented as relative to SAF-A expression wildtype cells. F: Immunofluorescence of prometaphase cells with wildtype Ki67, depletion of Ki67, and co-depletion of Ki67 and overexpression of SAF-A AA Flag.

## References

1. Alimenti, K, Mazzocca, M, Hansen, AS, and Blower, MD (2026). SAF-A/HNRNPU regulates euchromatin dynamics and is required for nuclear envelope integrity. bioRxiv.

2. Booth, DG, Beckett, AJ, Molina, O, Samejima, I, Masumoto, H, Kouprina, N, Larionov, V, Prior, IA, and Earnshaw, WC (2016). 3D-CLEM Reveals that a Major Portion of Mitotic Chromosomes Is Not Chromatin. Mol Cell 64, 790–802.

3. Booth, DG, Takagi, M, Sanchez-Pulido, L, Petfalski, E, Vargiu, G, Samejima, K, Imamoto, N, Ponting, CP, Tollervey, D, Earnshaw, WC, et al. (2014). Ki-67 is a PP1-interacting protein that organises the mitotic chromosome periphery. eLife 3, e01641.

4. Caudron-Herger, M, Rusin, SF, Adamo, ME, Seiler, J, Schmid, VK, Barreau, E, Kettenbach, AN, and Diederichs, S (2019). R-DeeP: Proteome-wide and Quantitative Identification of RNA-Dependent Proteins by Density Gradient Ultracentrifugation. Mol Cell 75, 184– 199.e10.

5. Cuylen, S, Blaukopf, C, Politi, AZ, Müller-Reichert, T, Neumann, B, Poser, I, Ellenberg, J, Hyman, AA, and Gerlich, DW (2016). Ki-67 acts as a biological surfactant to disperse mitotic chromosomes. Nature 535, 308–312.

6. Cuylen-Haering, S, Petrovic, M, Hernandez-Armendariz, A, Schneider, MWG, Samwer, M, Blaukopf, C, Holt, LJ, and Gerlich, DW (2020). Chromosome clustering by Ki-67 excludes cytoplasm during nuclear assembly. Nature 587, 285–290.

7. Endl, E, and Gerdes, J (2000). Posttranslational modifications of the KI-67 protein coincide with two major checkpoints during mitosis. J Cell Physiol 182, 371–380.

8. Garwain, O, Sun, X, Iyer, DR, Li, R, Zhu, LJ, and Kaufman, PD (2021). The chromatin-binding domain of Ki-67 together with p53 protects human chromosomes from mitotic damage. Proc Natl Acad Sci USA 118, e2021998118.

9. Hasegawa, Y, Brockdorff, N, Kawano, S, Tsutui, K, Tsutui, K, and Nakagawa, S (2010). The Matrix Protein hnRNP U Is Required for Chromosomal Localization of Xist RNA. Dev Cell 19, 469–476.

10. Hernandez-Armendariz, A, Sorichetti, V, Hayashi, Y, Koskova, Z, Brunner, A, Ellenberg, J, Šarić, A, and Cuylen-Haering, S (2024). A liquid-like coat mediates chromosome clustering during mitotic exit. Mol Cell 84, 3254–3270.e9.

11. Hervé, S, Scelfo, A, Bersano Marchisio, G, Grison, M, Vaidžiulytė, K, Dumont, M, Angrisani, A, Keikhosravi, A, Pegoraro, G, Deygas, M, et al. (2025). Chromosome mis-segregation triggers cell cycle arrest through a mechanosensitive nuclear envelope checkpoint. Nat Cell Biol 27, 73–86.

12. Hosea, R, Hillary, S, Naqvi, S, Wu, S, and Kasim, V (2024). The two sides of chromosomal instability: drivers and brakes in cancer. Signal Transduct Target Ther 9, 75.

13. Ma, K, Luo, M, Xie, G, Wang, X, Li, Q, Gao, L, Yu, H, and Yu, X (2022). Ribosomal RNA regulates chromosome clustering during mitosis. Cell Discov 8, 51.

14. Marenda, M, Michieletto, D, Czapiewski, R, Stocks, J, Winterbourne, SM, Miles, J, Fleming, OC, Lazarova, E, Chiang, M, Grimes, GR, et al. (2024). Nuclear RNA forms an interconnected network of transcription-dependent and tunable microgels. bioRxiv.

15. Nozawa, R-S, Boteva, L, Soares, DC, Naughton, C, Dun, AR, Buckle, A, Ramsahoye, B, Bruton, PC, Saleeb, RS, Arnedo, M, et al. (2017). SAF-A Regulates Interphase Chromosome Structure through Oligomerization with Chromatin-Associated RNAs. Cell 169, 1214– 1227.e18.

16. Palozola, KC, Donahue, G, Liu, H, Grant, GR, Becker, JS, Cote, A, Yu, H, Raj, A, and Zaret, KS (2017). Mitotic Transcription and Waves of Gene Reactivation During Mitotic Exit. Science 358, 119–122.

17. Perea-Resa, C, Bury, L, Cheeseman, IM, and Blower, MD (2020). Cohesin Removal Reprograms Gene Expression upon Mitotic Entry. Mol Cell 78, 127–140.e7.

18. Ren, B, Zhong, Y, Yang, Y, Chang, S, Li, Y, You, M, Shan, G, Wang, X, and Chen, E (2025). Chromatin-associated α-satellite RNA maintains chromosome stability by reestablishing SAF-A in the mitotic cell cycle. Nucleic Acids Res 53, gkaf294.

19. Roshon, MJ, and Ruley, HE (2005). Hypomorphic mutation in hnRNP U results in post- implantation lethality. Transgenic Res 14, 179–192.

20. Saiwaki, T, Kotera, I, Sasaki, M, Takagi, M, and Yoneda, Y (2005). In vivo dynamics and kinetics of pKi-67: Transition from a mobile to an immobile form at the onset of anaphase. Exp Cell Res 308, 123–134.

21. Santaguida, S, and Amon, A (2015). Short- and long-term effects of chromosome mis- segregation and aneuploidy. Nat Rev Mol Cell Biol 16, 473–485.

22. Sharp, JA, Perea-Resa, C, Wang, W, and Blower, MD (2020). Cell division requires RNA eviction from condensing chromosomes. J Cell Biol 219, e201910148.

23. Sharp, JA, Sparago, E, Thomas, R, Alimenti, K, Wang, W, and Blower, MD (2025). Role of the SAF-A/HNRNPU SAP domain in X chromosome inactivation, nuclear dynamics, transcription, splicing, and cell proliferation. PLoS Genet 21, e1011719.

24. Sharp, JA, Thomas, R, Sparago, E, Alimenti, K, Wang, W, and Blower, MD (2026). The SAF- A/HNRNPU ATPase and RGG domains are important for XIST RNA localization, nuclear dynamics, RNA splicing, and cell proliferation. Mol Biol Cell 37, br22.

25. Skrajna, A, Goldfarb, D, Kedziora, KM, Cousins, EM, Grant, GD, Spangler, CJ, Barbour, EH, Yan, X, Hathaway, NA, Brown, NG, et al. (2020). Comprehensive nucleosome interactome screen establishes fundamental principles of nucleosome binding. Nucleic Acids Res 48, 9415–9432.

26. Sobecki, M, Mrouj, K, Colinge, J, Gerbe, F, Jay, P, Krasinska, L, Dulic, V, and Fisher, D (2017). Cell-Cycle Regulation Accounts for Variability in Ki-67 Expression Levels. Cancer Res 77, 2722–2734.

27. Takagi, M, Ono, T, Natsume, T, Sakamoto, C, Nakao, M, Saitoh, N, Kanemaki, MT, Hirano, T, and Imamoto, N (2018). Ki-67 and condensins support the integrity of mitotic chromosomes through distinct mechanisms. J Cell Sci 131, jcs212092.

28. Tedeschi, A, Wutz, G, Huet, S, Jaritz, M, Wuensche, A, Schirghuber, E, Davidson, IF, Tang, W, Cisneros, DA, Bhaskara, V, et al. (2013). Wapl is an essential regulator of chromatin structure and chromosome segregation. Nature 501, 564–568.

29. Tsherniak, A, Vazquez, F, Montgomery, PG, Weir, BA, Kryukov, G, Cowley, GS, Gill, S, Harrington, WF, Pantel, S, Krill-Burger, JM, et al. (2017). Defining a Cancer Dependency Map. Cell 170, 564–576.e16.

30. Watanabe, R, Perea-Resa, C, and Blower, MD (2025). Robust CENP-A incorporation in human cells is independent of transcription and cohesin components. Mol Biol Cell 36, br30.

31. Yamazaki, H, Kosako, H, and Yoshimura, SH (2020). Quantitative proteomics indicate a strong correlation of mitotic phospho-/dephosphorylation with non-structured regions of substrates. Biochim Biophys Acta Proteins Proteom 1868, 140295.

32. Yamazaki, H, Takagi, M, Kosako, H, Hirano, T, and Yoshimura, SH (2022). Cell cycle-specific phase separation regulated by protein charge blockiness. Nat Cell Biol 24, 625–632.

33. Ye, J, Beetz, N, O’Keeffe, S, Tapia, JC, Macpherson, L, Chen, WV, Bassel-Duby, R, Olson, EN, and Maniatis, T (2015). hnRNP U protein is required for normal pre-mRNA splicing and postnatal heart development and function. Proc Natl Acad Sci USA 112, E3020–E3029.

34. Yesbolatova, A, Saito, Y, Kitamoto, N, Makino-Itou, H, Ajima, R, Nakano, R, Nakaoka, H, Fukui, K, Gamo, K, Tominari, Y, et al. (2020). The auxin-inducible degron 2 technology provides sharp degradation control in yeast, mammalian cells, and mice. Nat Commun 11, 5701.

35. Yuan, X, Yan, L, Chen, Q, Zhu, S, Zhou, X, Zeng, L-H, Liu, M, He, X, Huang, J, Lu, W, et al. (2024). Molecular mechanism and functional significance of Wapl interaction with the Cohesin complex. Proc Natl Acad Sci USA 121, e2405177121.

